# Analysis of retracted publications in cancer research 2000 – 2025

**DOI:** 10.64898/2026.12.21.775811

**Authors:** David Robert Grimes

**Affiliations:** TCD Biostatistics Unit, Discipline of Public Health and Primary Care, School of Medicine, Trinity College Dublin, Dublin, Ireland

## Abstract

**Importance:** Cancer research is vital to identify new therapies and improve survival. Recent years however had seen increased concerns that much published cancer research may be unreliable, including cases of outright fraud. Untrustworthy cancer science misguides scientific endeavour and ultimately harms patients, but the extent of the problem is currently unquantified.

**Objective:** To systemically analyse trends in unreliable cancer publications over last 25 years.

**Design, Setting, and Participants:** Using the Retraction Watch / Cross-Ref citation database, Scopus records, and OpenAlex data (accessed June 24^th^ 2026), we analysed cancer papers originally published between 2000 - 2025 inclusive, extracting reasons for retraction, time to retraction, and origin. Contrasting these to a corpus of non-retracted cancer papers, we modelled trends in this cross-sectional analysis of retracted cancer works. A mixed-effect interrupted time series model was employed to interrogate citation dynamics.

**Results:** Between 2000-2025, publications doubled every 12.1 years while retractions doubled every 5.5 years. Over the interim, approximately 1 in every 354 cancer papers were retracted, most (77.4%) for research misconduct, rising to 1 in every 147 papers retracted in 2022. Median time to retraction was 29 months. China had both the greatest proportion of retractions (66.2%) and disproportionate Relative Risk of Retraction (RRR = 4.57, 95% CI 4.45-4.69) with Saudi Arabia (RRR = 2.60, 95% CI: 2.23 – 3.04), Iran (RRR = 1.45, 95% CI 1.23 – 1.70), Egypt (RRR = 1.63, 95% CI 1.31 – 2.04), and India (RRR = 1.13, 95% CI 1.02 – 1.24) also disproportionately represented. Analysis of citations suggested that while retraction markedly reduced citation propensity, 23.1% of all citations accrued after retraction with 3.2% of retracted works garnering over 100 citations.

**Conclusions and relevance:** Despite its critical role, unreliable cancer research is a growing problem with misconduct rather than scientific error accounting for most retractions.

**Funding:** This work received no specific funding.

**Question:** How common is unreliable cancer research, and how do we quantify the trends in unreliable publications over 25 years?

**Findings:** This systematic analysis found over 7000 retracted publications in cancer research in the interim from 2000-2025, the majority of which were retracted for research misconduct (77.4%) with a median time to retraction of 29 months. There was substantial variation in national retraction rates, with countries including China, Saudi Arabia, Egypt, Iran, and India having disproportionate cancer retractions even after adjustment for research output. Cancer retractions doubled every 5.5 years, whereas cancer publications took 12.1 years to double.

**Meaning:** There is a serious and growing problem with unreliable cancer research.

## Introduction

A fundamental precept of science is that scientific findings should be replicable. This is especially vital in medical research, where both preclinical and clinical studies inform not only research directions but patient treatment itself. Yet despite the critical importance of medical science, it is estimated that over 85% of published biomedical works constitute research waste, being either too poorly designed to answer their own research question or too poorly described for others to replicate or assess methodological rigour^1^.

Cancer research is not immune to such trends - a 2012 analysis found that 89% of landmark preclinical trials failed to replicate^2^, while a more extensive 8-year project to replicate seminal papers in preclinical cancer science was able to replicate less than half of the studies included^3^. Even when research is replicated, effect sizes tend to be smaller than initially reported and interventions more modest, a trait also observed in cancer replications^3^. This same problem extends to clinical trials too. In principle, studies involving patients involve more oversight, ethical approvals, and ideally preregistration, all of which should lend themselves to more reliable results. But this has not always been the case in cancer research, and several high-profile clinical trials have subsequently show to be unreliable or even outright fabricated^4-8^.

There are many reasons publication in cancer research can be unreliable. A recent analysis of research waste and sustainability in cancer by the author^9^ suggested these could broadly be divided into three major categories; P-hacking, the application of inappropriate statistical tests or data-filtered to arrive at or buttress a conclusion not justified by the data; Outcome switching, where end points are switched or substituted with inappropriate surrogate outcomes; and fraud, the deliberate manipulation of findings, including altering of data or images, peer-review manipulation, and plagiarism. A recent study found that a high proportion of cancer research papers contained hallmarks of being produced by academic paper-mills, where authorship is sold on low-quality or outright fraudulent academic works^10^.

Estimating the true prevalence of suspect research is inherently difficult, given much of it is by nature deliberately hidden. Even when works contain honest scientific errors, it is not always clear how extensive these are and whether they will alter a work’s conclusions. Retractions provide an insight into this problem. As the chief formal mechanism academic journals use to disavow flawed research and ensure the integrity of the scientific record, retraction records provide an invaluable window into the reliability of scientific work.

While retractions are by their nature a measure used in extreme cases, they provide a formal record of cases where research was unreliable or otherwise compromised, and where the violation exceeded mere corrective. Consequently, they function as a important proxy for the trends in a given research field. In this work, we interrogate the Retraction Watch / CrossRef database (RWDB) for retracted cancer works originally published between 2000-2025 inclusive, analysing the properties and reasons for retractions, and temporal and national trends over time in cancer research, as well as citation dynamics pertaining to suspect works.

## Methods

### Data extraction (Retraction Watch database, Scopus, and OpenAlex)

The RWDB is a repository of retracted publications and their associated metadata, including digital object identifier (DOI), year of publication, year of retraction, journal, reasons listed for retraction, updated daily. The database was downloaded in CSV format on June 24^th^ 2026. Cancer papers were detected by a search strategy, of journals title containing the terms “cancer”, “oncology”, “tumor”, or “tumour”, and of any paper with the any of these terms, or any of the terms “carcinoma”, “sarcoma”, “leukemia”, “lymphoma”, “myeloma”, “blastoma”, “glioma”, or “melanoma”. From this, any paper originally published between 2000- and 2025 were included. RWDB also lists corrections and expressions of concern, so these were excluded from analysis to yield only retractions.

As the RWDB does not use MESH terms, we used the same keyword searches for a similar sample of papers from a general indexing repository, the Scopus database. Searching with the same terms for the same period for publication allowed the creation of a direct comparison criteria between 2000-and 2025 extracted, and calculation of total relevant publications per year. In addition to this, the Scopus database was searched by national output to ascertain the publication output per nation for adjustment of the Retraction Hazard Ratio, defined later in this section.

Finally, citation data for any relevant publication identified in the RWDB was captured using OpenAlex with a custom R function which imported citation data by year via using the retracted article DOI. All code R code is supplied in the supplementary material.

### Analysis of Rationales for Retraction

To ascertaining the reason for cancer paper retractions, we stratified relevant papers from the retraction watch database and analysed flagged reasons. The RWBD captures the rationale by journals for retraction, which can be inconsistent and usually has multiple entered reasons. For example, a paper may be flagged by a journal as having image integrity concerns and also flagged as fraudulent or flagged for just one of these reasons, with different journal networks using different phrasing. In this work, we created a master coding table with categories including Date Integrity Concerns, Image Integrity Concerns, Fraud and Fabrication, Scientific Errors, Plagiarism, and several others. This allowed a rapid count of papers matching a given retraction category, and this analysis was performed on all papers in the database, with R code and look-up table logic given in the supplementary material.

### Temporal and national trends in retractions

For all identified publications, the retraction date and original publication date for each publication were identified, and the interval between them calculated. Retraction time exhibited an approximately exponential distribution, so an approximate function for retraction time was fit to the data, and the essential descriptive statistics for retracted publications extracted.

To assess temporal trends in retraction rates, the rate of retractions by publication year was ascertained by finding the number of retraction publications in the RWBD by original publication year, and estimating this as a proportion of the Scopus data on total annual publications matching the search criteria as previously described. As retractions take time to accrue, we cut off omitted years more than the mean of the retraction time previously calculated from the fit to avoid artificially lowering the curve. As result rate growth appeared to obey an approximately exponential curve, we employed a linear regression of the natural logarithm of annual retraction rate against publication year.

For national analysis, national affiliation information was extracted from the RWBD, and raw number of retractions per country (*R*_N_) were calculated and divided by the total number of retractions (*R*_T_) to yield the proportion of retractions per nation. As different countries can have hugely different total research outputs, we also derived a Retraction Risk Ratio (RRR), finding the total number of outputs from a given country in the decade between 2014-2024 (∑ *P*_*n*_) as a proportion of the total number of publications in the same interim, (*P*_*T*_). The RRR for every nation in the RWDB was defined as

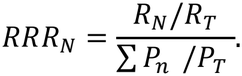

This yields a metric analogous to the risk ratio of a given country, facilitating ease of comparison between nations with vastly different research outputs. Code for all these analyses is supplied in the supplementary materials.

### Citation analysis

Citations by year were extracted for each retracted paper using OpenAlex, alongside publication year and retraction year. Citation behaviour varies hugely with journal and paper, so to investigate how retraction impacted citation behaviour, we implemented an interrupted time-series mixed-effects model which modelled annual citations with a segmented linear mixed-effects regression centred on the year of retraction. Time was expressed as years relative to retraction (*t*=0, corresponding to the retraction year). The model estimated the pre-retraction trend, an immediate level change at retraction, and a change in slope following retraction, and to account for the repeated annual observations within papers the *i* papers, each paper was assigned a random intercept and slope. This model is given by

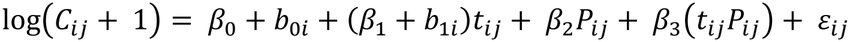

where *j* gives time in year, C_*ij*_ is the citations of paper *i* at year *j, β*_0_ is expected log-citations prior to retraction, *β*_1_ is the pre-retraction annual trend, *β*_2_ the post-retraction step-change (P is a binary 0 / 1 for pre and post retraction respectively) and *β*_3_ the post-retraction citation slope, while *b*_0_ and *b*_1_ are publication specific parameters. Additionally, a crude count of citation and citation density (citations over time both prior and post retraction) were also calculated and compared with a paired Wilcoxon signed-rank test to ascertain changes in citations prior and post retraction. Finally, the most-cited retracted papers were identified from the raw analysis. R code for all this analysis is provided in the supplementary material.

## Results

### Analysis of Rationales for Retraction

The search of RWDB found 7679 cancer relevant publications published originally between 2000 and 2025. Table 1 gives an overview of extracted reasons (and their proportion in the database) for retraction in scientific publications, with the caveat that a paper can be listed as retracted for multiple reasons. It is notable that scientific error is listed as a reason for just 32.9% of the total retraction. Papers tagged as having at least one unambiguous misconduct tags (Fraud, Fabrication, Falsification; Plagiarism; Paper mills; Peer-review fraud, AI generation) accounted for 5941 of the publications retracted (77.4%). Where article type was unambiguous in the RWBD, 6696 (87.2%) were denoted as research articles, 296 (3.9%) clinical studies, 179 (2.3%) meta-analyses, 175 (2.3%), 78 conference papers (1.0%) and 63 case studies (0.8%). The remaining 192 entries (2.5%) had ambiguous details in the RWDB.

**Table 1:** Reasons for retraction (reasons not mutually exclusive)

| **Reason for Retraction** | **Number of publications / Percentage of Retractions** |
|---|---|
| Data integrity concerns | 3982 (51.9%) |
| Image integrity concerns | 3515 (45.8%) |
| Plagiarism | 3257 (42.4%) |
| Fraud, Fabrication, Falsification | 2983 (38.8%) |
| Scientific Errors | 2528 (32.9%) |
| Paper mill production | 2250 (29.3%) |
| Peer-review fraud | 1791 (23.3%) |
| Computer generation / AI generation | 688 (9.0%) |
| Ethical violations | 433 (5.6%) |

### National and temporal trends in retractions

Figure 1 depicts the distribution of times to retraction for identified cancer papers with full interval data in the RWDB. Time to retraction obeyed an approximately exponential distribution, with a meantime of 42 months and a median time of 29 months to retractions. Scopus data between 2000-2025 yielded 2,716,023 relevant papers with search strategy described, giving a crude retraction rate over the entire interval of 0.28%, or one retracted paper per every 354 published approximately.

**Figure 1.**
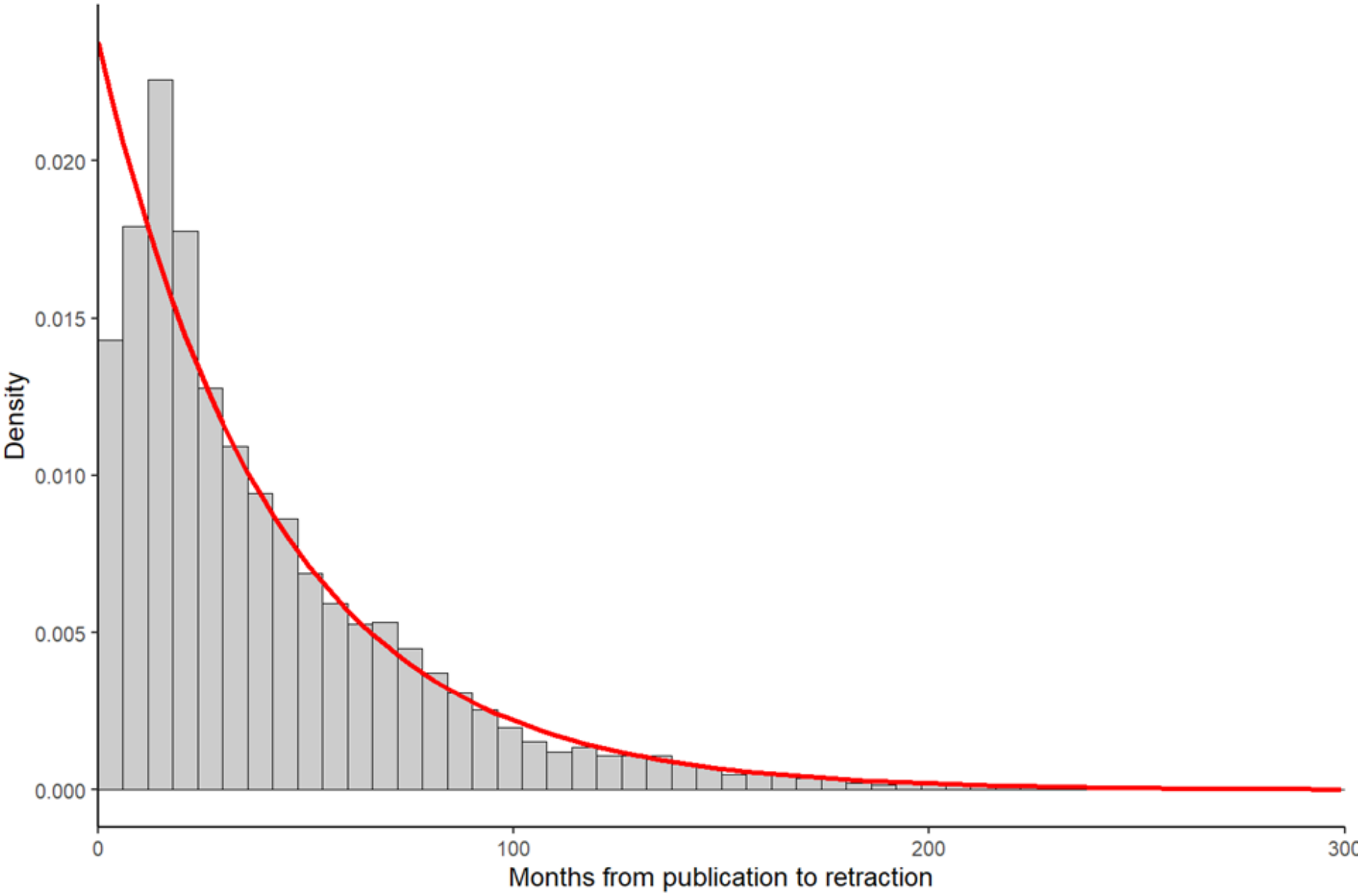
Time to retraction for flawed cancer papers. Retractions followed an approximately exponential distribution, given by red line. Mean time to retraction 42 months and median time to retraction 29 months.

Figure 2 gives the total retractions per year, show up to 2022, corresponding to 2025 minus the median time to retraction as previously calculated, to account for delays in retractions from year of publications. The lowest retraction rate was in 2000, the first year of the window, with only 16 of 46,433 relevant papers retracted (0.03%, or 1 in 2903 papers). This rate has grown steadily over time, to a high of 921 retractions in 135,166 papers (0.68%, 1 retraction in every 147 papers) in 2019. While number of publications grew exponentially over the period with a doubling time of 12.1 years, retractions grew at a much grew at a rate far in excess of this, with the fitted model indicating that the retraction percentage increased by a factor of 1.135 per year, equivalent to an average annual increase of 13.5%, or a doubling time for retraction rate of 5.5 years.

**Figure 2.**
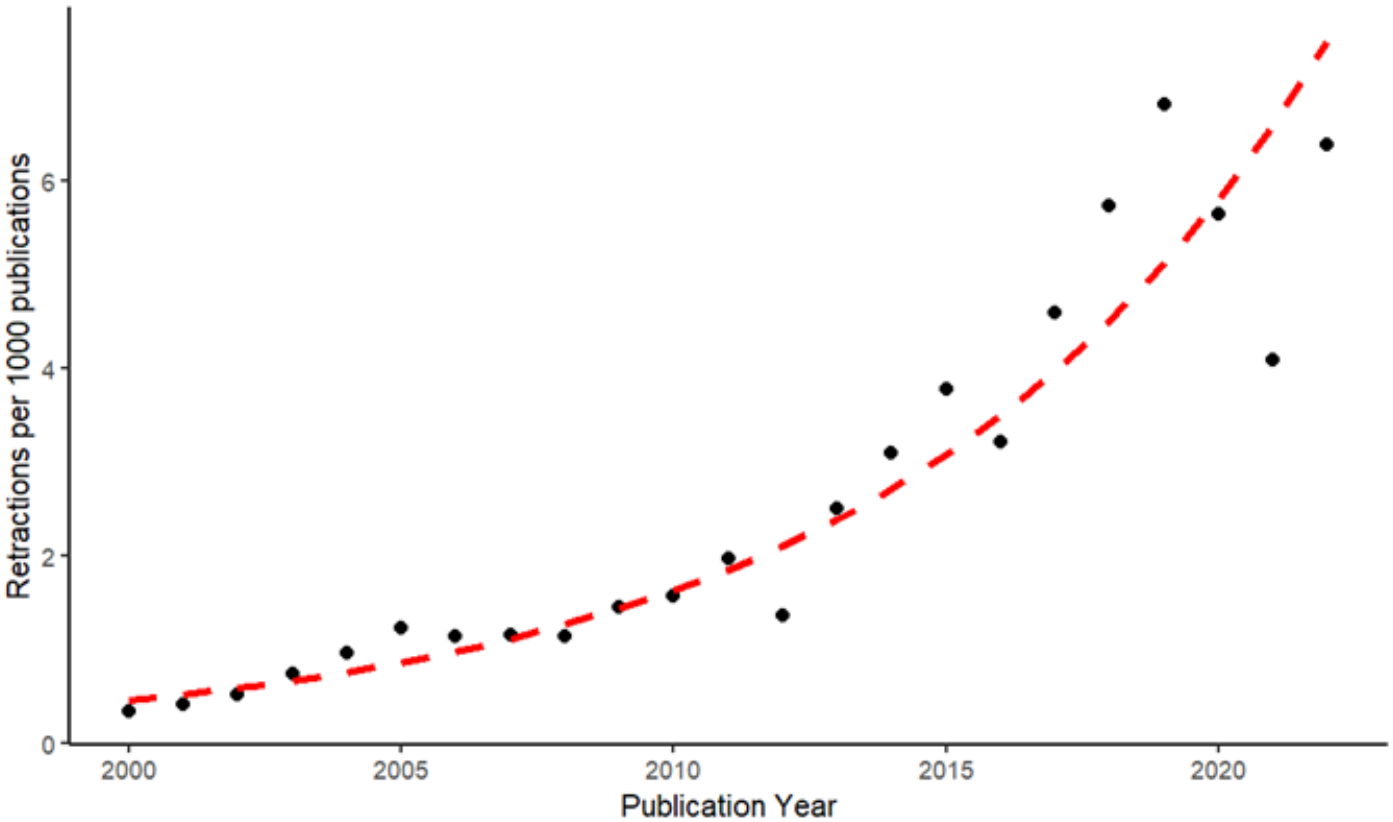
Cancer research retraction rate by year (2000 - 2022) in terms of numbers of papers retracted per 1000 publications. The dotted red line is a fitted exponential function. Annual data given to 2022 to account for expected delays in retractions. See text for details.

Table 2 gives both the raw count and share of retracted papers for all countries with over 1% of total retractions, and national RRR adjusted for risk relative to output. China has both the greatest number of retracted cancer papers, and the highest RRR, suggesting their retractions in cancer science exceed even the expected number from the country with the world’s largest research output. Saudi Arabia has the second highest RRR, despite having only a small share of the world’s research output, with Iran, India, and Egypt also having an RRRs significantly above unity.

**Table 2:**
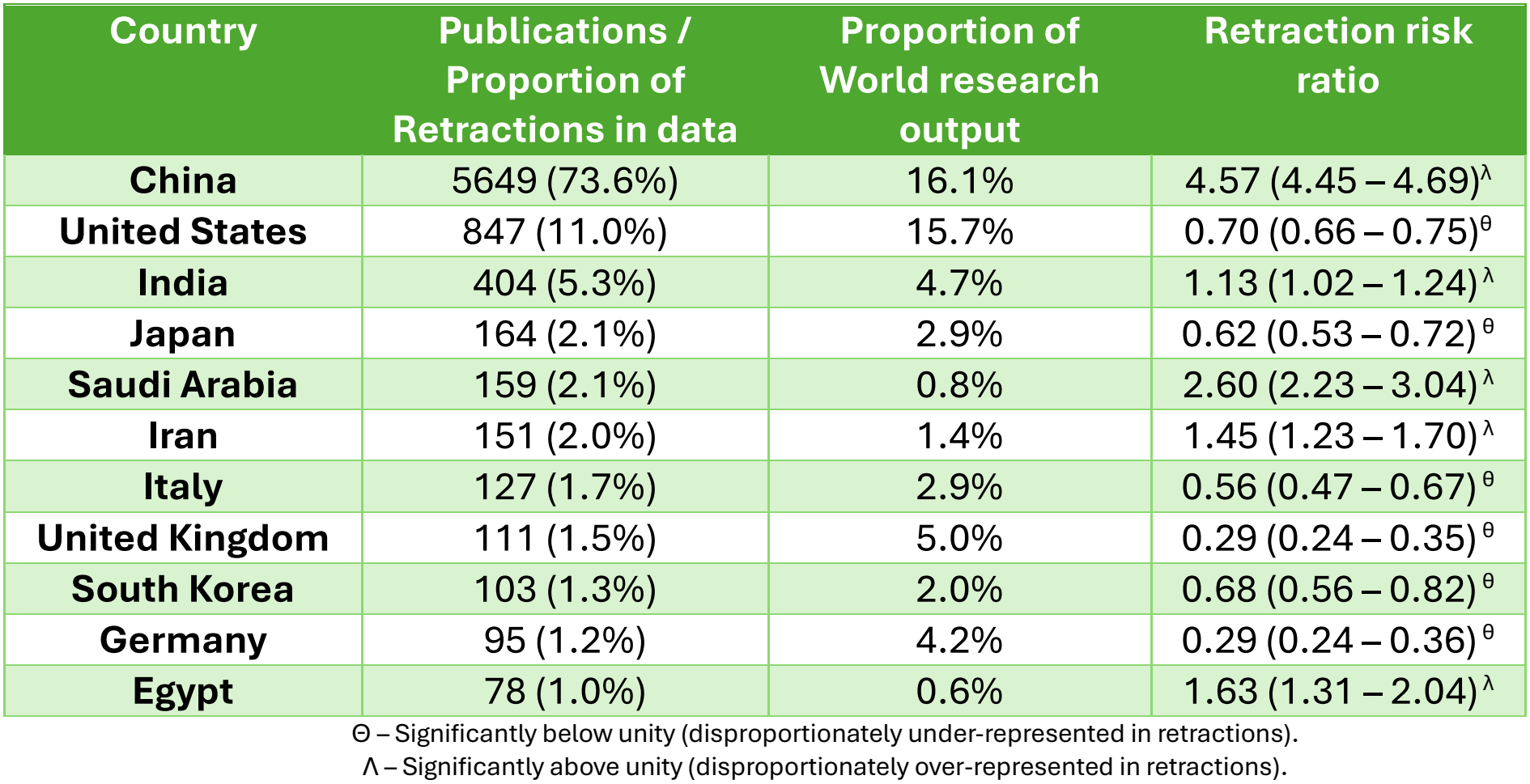
Countries with highest retractions and retraction hazard rates.

### Citation analysis

The mixed-effect model was applied to all retracted papers with data in OpenAlex, which found citation data for 7507 papers (97.8%) of the retracted papers. Model outputs suggested that prior to retraction, there was evidence of modest growth in paper citations per year (*β*_1_ = 0.02, SE = 0.0024, ~2% annual increase in citations) with a rapid step-like decline in citations immediately following retraction (*β*_2_ = −0.23, SE = 0.008, ~20.5% immediate drop in citations) and a decline in citations after retraction (*β*_3_ = −0.13, SE = 0.003, an approximately ~10.3% drop in citations per year post retraction). Model results fitted to data are shown in figure 3. A Wilcoxon-rank signed test on citations before and after retraction was highly significant (P < 10^−15^ with the median of citations before retraction being 9 and cites after retraction 2. In the entire set of retracted papers, there were 144,636 cites before retraction to all works in the corpus, versus 43,489 after, with 23.1% of all cites coming after retraction.

**Figure 3.**
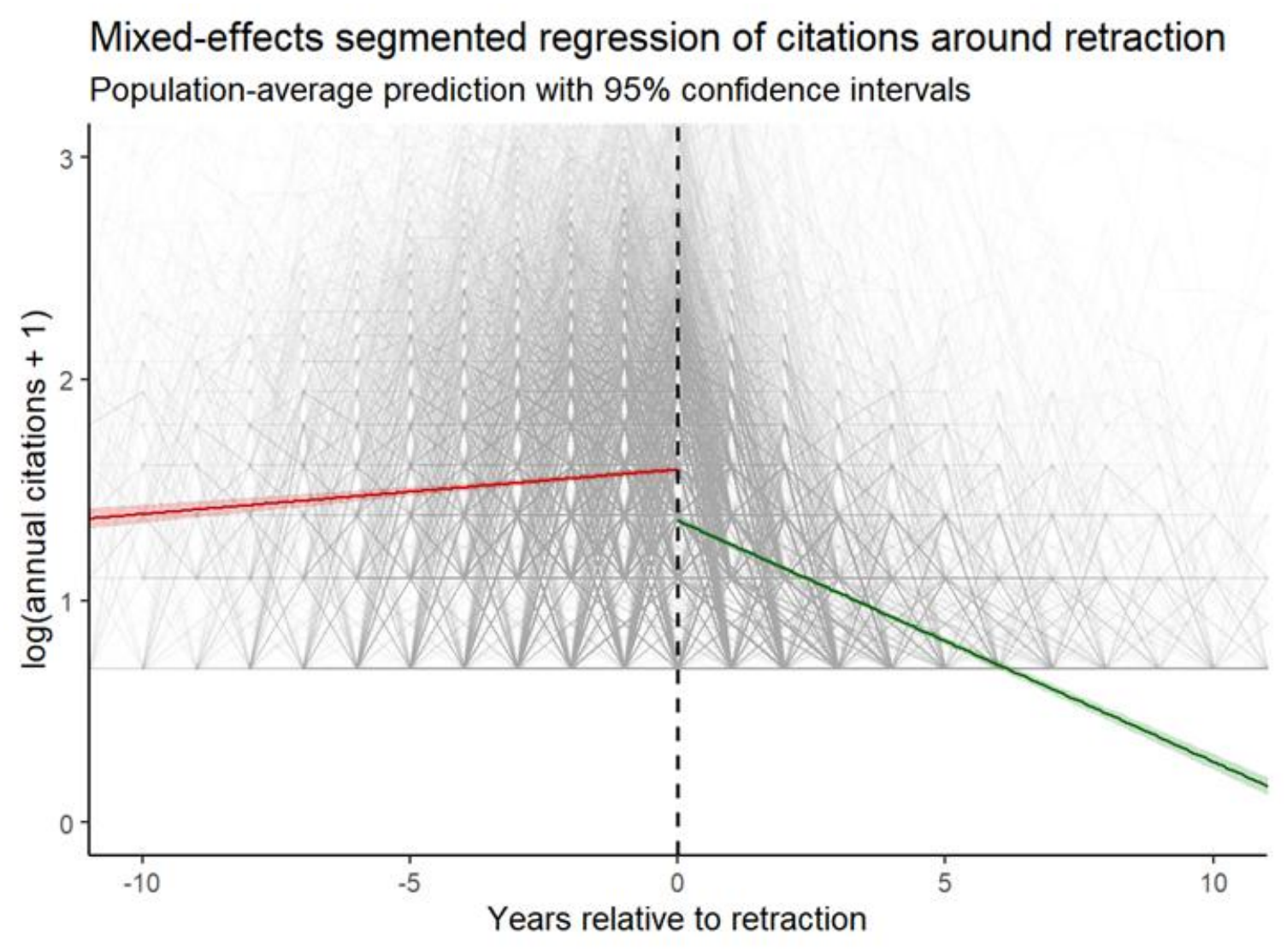
Citation model - red line depicts trend prior to retraction, green line post retraction with grey points individual trajectories. Times axis truncated to +/- 10 years for clarity, y-axis truncated to 3 (~19 annual citations)

This suggests that retraction does markedly reduce the rate at which papers are cited, but often that substantial citations can still accrue. Of the relevant papers, 249 (3.2%) had over 100 citations, with the most 20 most cited retracted papers given in table 3, each with between 415 – 2069 citations.

**Table 3:** 20 Most cited retracted cancer papers 2000-2025.

| **Paper (Journal)** | **Year published / retracted** | **Cites** | **Reason for retraction** |
|---|---|---|---|
| **MicroRNA signatures of tumor-derived exosomes as diagnostic biomarkers of ovarian cancer (Gynecologic Oncology)** | 2008 - 2023 | 2069 | Falsification, Fabrication, Plagiarism |
| **Apoptosis and molecular targeting therapy in cancer (Biomed Res Int)** | 2014-2020 | 1111 | Plagiarism |
| **Microbiome analyses of blood and tissues suggest cancer diagnostic approach (Nature)** | 2020-2024 | 1041 | Scientific Errors |
| **Selective killing of cancer cells by a small molecule targeting the stress response to ROS (Nature)** | 2011-2018 | 1014 | Image integrity concerns |
| **CircHIPK3 promotes colorectal cancer growth and metastasis by sponging miR-7 (Cell disease & Death)** | 2018-2024 | 715 | Image integrity concerns |
| **miR-221&222 regulate TRAIL resistance and enhance tumorigenicity through PTEN and TIMP3 downregulation (Cancer Cell)** | 2009-2022 | 636 | Plagiarism, Image integrity concerns |
| **A pleiotropically acting microRNA, miR-31, inhibits breast cancer metastasis (Cell)** | 2009-2015 | 593 | Falsification |
| **m6A mRNA methylation initiated by METTL3 directly promotes YAP translation and increases YAP activity by regulating the MALAT1-miR-1914-3p-YAP axis to induce NSCLC drug resistance and metastasis (J Hematol Oncol)** | 2019-2023 | 584 | Image integrity concerns |
| **RNA m6A methylation regulates the epithelial mesenchymal transition of cancer cells and translation of Snail (Nature Comms)** | 2019-2023 | 555 | Scientific Errors, Image Integrity concerns |
| **Roles of the PI3K/AKT/mTOR signalling pathways in neurodegenerative diseases and tumours (Cell Biosci)** | 2020-2021 | 547 | Plagiarism |
| **Global Increase in Breast Cancer Incidence: Risk Factors and Preventive Measures (Biomed Res Int).** | 2022-2023 | 544 | Peer-review fraud |
| **The hypoxic cancer secretome induces pre-metastatic bone lesions through lysyl oxidase (Nature)** | 2015-2023 | 470 | Image integrity concerns |
| **Spontaneous human adult stem cell transformation (Cancer Res)** | 2005 - 2010 | 467 | Scientific Errors |
| **Hypoxia-inducible factors are required for chemotherapy resistance of breast cancer stem cells (PNAS)** | 2014 - 2022 | 461 | Image integrity concerns |
| **Long non-coding RNA PVT1 promotes tumor progression by regulating the miR-143/HK2 axis in gallbladder cancer (Molecular Cancer)** | 2019 - 2025 | 437 | Image integrity concerns |
| **Acriflavine inhibits HIF-1 dimerization, tumor growth, and vascularization (PNAS)** | 2009 - 2023 | 426 | Image Integrity concerns, Fabrication |
| **Green Synthesis of Metallic Nanoparticles and Their Potential Applications to Treat Cancer (Front. Chem)** | 2020 - 2023 | 426 | Plagiarism |
| **circRNA_100290 plays a role in oral cancer by functioning as a sponge of the miR-29 family (Oncogene)** | 2017 - 2019 | 419 | Data integrity concerns, Image Integrity concerns |
| **Downregulation of p53-inducible microRNAs 192, 194, and 215 impairs the p53/MDM2 autoregulatory loop in multiple myeloma development (Cancer Cell)** | 2010 - 2022 | 416 | Falsification, Fabrication |
| **Liver transplantation for hepatocellular carcinoma: Hangzhou experiences (Transplantation)** | 2008 - 2019 | 415 | Ethical violations |

## Discussion

### Principle findings

Between 2000 and 2025, cancer publications grew at an exponential rate, with publications doubling every 12.1 years. Yet even allowing for the growth in cancer papers in this interim, the rate of retractions grew far in excess of this, doubling every 5.5 years. Over this interim, approximately 1 in every 354 cancer papers identified were retracted. Of these works, the vast majority (77.4%) were retracted for unambiguous and deliberate misconduct. As retraction is an extreme measure rarely undertaken, this is undoubtedly an underestimate of the true extent of unreliable publications.

There was striking heterogeneity in national retractions and relative retraction rate. China and the USA have the greatest publication output of any nations, accounting for 16.1% and 15.7% of the total respectively. Yet despite the similarity of raw output, their cancer retractions are markedly different: Chinese institutions accounted for a large majority of retracted cancer publications (62.7%) whereas the US accounted for only 9.7%. Accordingly, China’s RRR of 3.89 contrasted with RRR = 0.60 in the USA, an almost 6.5-fold difference in the adjusted risk of retraction. Saudi Arabia also had a strikingly high RRR of 2.89, with Iran having a RRR of 1.23, also significantly above unity. Most highly-productive countries had RRRs significantly less than unity, while India crossed unity with 95% confidence interval 0.87 – 1.06.

Whether these clear national differences speak to a true underlying difference in the rate of dubious publication remains an open question worthy of further investigation. A recent investigation in BMJ^10^ used a machine-learning approach to identify papers that may have originated from paper-mills. In that analysis, China had the highest proportion (36%) of papers flagged for hallmarks of paper-mill production, followed by Iran (20%), Saudi Arabia (16%), Egypt (15%), Pakistan (13%) and Malayasia (13%). By contrast, only 2% of US cancer research was flagged. While the methodology used in that analysis is not directly comparable to the approach demonstrated here, the representation of similar countries in both works is noteworthy.

It is also worth noting that Scancar et al took a machine-learning approach, which some authors suggesting may have biased their detection towards non-English speaking countries^11^. Whether national differences are reflective of true underlying differences between counties or a by-product of fabrications from non-English speaking countries being easier to detect is beyond the scope of this work, but it is worth noting that concerns about Chinese cancer data has been voiced for well over a decade, including an investigation by the Chinese Foods and Drug Administration in 2016 which found that 80% of data submitted for Clinical trials was unreliable^12^.

While most papers are retracted within 30 months of publication, many persist long beyond this, with 428 publications (5.6%) persisting beyond 5 years and 1 taking almost 25 years to retract. And while the analysis in this work suggests that citations appear to drop off markedly both immediately after retraction and in the subsequent era, unreliable papers can continue to accrue citations, with almost a quarter of all citations occurring after retraction.

### Strengths and Limitations

While the major strength of this analysis is the quantification and stratification of cancer retractions and the factors associated with them, there are several limitations of this analysis which should be considered. It should be noted that the sample analysed cannot be considered a complete count – more papers published in this interval will ultimately be retracted in future, rendering the figure reported the best-case scenario. Additionally, while it is the most updated database, the RWDB has missing data and is not perfect ledger of all retractions, nor are the details always correct. As a result, relevant retracted papers are almost certainly missing from the record. This concern is somewhat tempered by the fact that in the over 2.7 million papers found in the Scopus search, Scopus analytics report 0.3% of that total as retracted, in high agreement with our RWDB estimate of 0.28% over the 25-year period in question. Additionally, the *RRR*_*N*_ in this work used for international comparison was defined over a 10-year period of national research outputs are derived from Scopus data. This can change over time but should be sufficiently accurate for the period reported in this work.

The keyword searching for cancer related papers in this work also underestimates the true number of cancer papers. While the Scopus search returned 2.7 million results, a PubMed search using cancer-related MESH terms (see supplementary material for search string) yields 3,224,974 in the same period, 18.7% more papers. This is as expected, because a keyword search will not find papers relevant to oncology which do not explicitly contain a relevant term; for example, “Radiotherapy” or “Vascular endothelial growth factor” might appear in a cancer-related paper without any other relevant terms in paper or journal title, but the search strategy in this work would not detect them. The choice to use keywords despite this limitation was to maintain methodological consistency between the RWDB. While papers will inevitably be missed, keyword searching allows a cross-sectional appraisal with identical terms for both the numerator and denominator so that relevant trends can be readily analysed.

It is also critical to note that retractions are typically an extreme measure. In many cases, they may be avoided by publishers for policy, legal, or prestige reasons, with editors reticent to deploy what they perceive as a drastic measure^15^. They are only likely to be deployed when the unreliable nature of a work is virtually incontrovertible. As corrections, clarifications, and expressions of concern are other tools available to editors, retractions likely represent the most egregious and least ambiguous cases of unreliable research. In this respect, retractions function as a “tip of the iceberg” for untrustworthy research, and the actual proportion of irreplicable science is likely much larger.

It is worthwhile to note that OpenAlex does not capture all citations, so the true number of citations may be higher. While some of these citations could be of negative sentiment or critical of the retracted work, previous bibliometric analysis suggests this is often not the case, and papers can be cited as support long after their ostensible removal from the scientific record^13,14^.

### Implications for Policy and Practice

Even in a field as vital as cancer research, this work lends further evidence that unreliable research is a real and growing threat to the integrity of biomedical science. There are myriad reasons for this, most obviously publish-or-perish pressure on scientists to produce outputs^16^. As publications are the currency of academia and inextricably tied to both funding and career advancement, there is a perverse incentive on researchers to produce papers and report novel results. This unfortunate situation benefits careless or unethical researchers at the expense of diligent ones, particularly as journals are strongly biased towards “novel” findings over robust null findings, even if an ostensibly novel result is illusory or methodologically vapid. This is short-sighted and harmful – it is equally important to know that an intervention doesn’t work as to know that it does, but fixation on novelty makes spurious positives more likely to be published. And while scientific endeavour may be ultimately self-correcting, propagation of false findings can take years of effort to strike from the scientific record, at huge cost^17^. The net result is that valuable time and resources are wasted on fruitless directions, to the detriment of patients.

How we can create sustainability and trustworthiness in cancer research is crucial and implicitly multifactorial problem. The author suggests^9^ that at minimum that we deploy a suite of approaches to improve research integrity, including the preregistration of protocols, documented adherence to reporting guidelines, and the sharing of raw data and analysis code^18^. Additionally, there should also be a culture of independent checking of statistical protocols prior to experimentation, clearing reporting of not only effect-size but biological rationale for the experiment in question^19^, and clear elucidation of the limits of a piece of research as well as consideration of alternative explanations and hypotheses. But most urgently perhaps, there is a clear need for a change in research culture; to publish less science of higher quality, engage in replication efforts, and to put the same premium on null results as significant findings

If quality in biomedical science is important to be achieved and ultimately maintained, it will require change not only from researchers, but journals, funders, and universities. Such change will not come easily and requires significant perception and practice change not only in cancer research, but across all biomedical science. This is not a trivial undertaking, but the alternative “business as usual” approach is simply no longer sustainable. Without intervention to curb unreliable science, we risk fatally undermining trust in research, and our aspirations to improve well-being for everyone.

### Conclusions

Retractions in cancer research stem chiefly not from honest scientific error, but from deliberate research misconduct. The growing rate of cancer retractions exceeds even the exponential growth rate of cancer research, and represents a serious and urgent threat to the integrity of cancer science.

## Ethics statement

### Ethical approval

Not applicable.

## Data availability statement

All data used in this study are publicly available, with the updated RWDB database available online at https://gitlab.com/crossref/retraction-watch-data. The version used in this study, downloaded June 24^th^ 2026, is included in the public GitHub repository, which also contains all other code for this paper. Publication data from Scopus for nations between 2014-2024 used for the RRR calculation is also included in this repository, as is the documentation for relevant source terms. This code is available at https://github.com/drg85/CancerRetraction.

## Footnotes

### Transparency

DRG affirms that the manuscript is an honest, accurate, and transparent account of the study being reported; that no important aspects of the study have been omitted; and that any discrepancies from the study as planned (and, if relevant, registered) have been explained.

### Dissemination to participants and related patient and public communities

This study did not involve human participants. Results and code are publicly available with this work.

